# Collagenase-Coated, Doxorubicin-Loaded PLGA Nanoparticles as Potential Agent for Controlled Septal Ablation for Inoperable Hypertrophic Cardiomyopathy: an *in vitro* and *ex vivo* Feasibility Study

**DOI:** 10.64898/2026.12.13.773734

**Authors:** Katherine M. Copeland, Uday Chintapula, Houjia Chen, Manjeet Singh, Yan Fan, Joyita Roy, Deepsundar Sahoo, Liping Tang, Zhi-Ping Liu, Zui Pan, Gaurav Sharma, Michael E. Jessen, Yi Hong, Matthias Peltz, Pietro Bajona, Kytai T. Nguyen, Jun Liao

**Affiliations:** Department of Bioengineering, University of Texas at Arlington, Arlington, TX 76010; Department of Cardiovascular and Thoracic Surgery, University of Texas Southwestern Medical Center, Dallas, TX 75390; Department of Internal Medicine and Molecular Biology, University of Texas Southwestern Medical Center, Dallas, TX 75390; College of Nursing and Health Innovation, University of Texas at Arlington, Arlington, TX 76010

**Keywords:** Hypertrophic cardiomyopathy (HCM), Alcohol septal ablation (ASA), Nanoparticle ablation system, Poly(lactic-co-glycolic-acid), Doxorubicin, Collagenase, Controlled ablation

## Abstract

Hypertrophic cardiomyopathy (HCM) is a genetic disease that causes abnormal thickening of the ventricular muscle, particularly the septum, leading to left ventricular outflow tract obstruction. Patients who are not candidates for septal myectomy may undergo alcohol septal ablation, in which 1–4 mL of alcohol is injected through a septal perforator to destroy excess septal tissue. However, the diffusive nature of pure alcohol can sometimes lead to uncontrolled myocardial necrosis beyond the intended ablation region, which causes a high complication profile for a minimally invasive technique. To address this limitation, we developed collagenase-coated, doxorubicin-loaded poly(lactic-co-glycolic acid) nanoparticles (COL-PLGA-DOX NPs) to achieve localized doxorubicin-induced destruction of the hypertrophic cardiomyocytes. Using a double emulsion technique, we have successfully fabricated and characterized COL-PLGA-DOX NPs, which had a spherical, smooth morphology, mean diameter of 181 ± 40.0 nm, and approximately 70% doxorubicin loading efficiency. More than 50% of the encapsulated doxorubicin was released over 14 days, with a rapid initial release during the first 48 hours. FT-IR analysis supported the incorporation of doxorubicin and the presence of collagenase in the nanoparticle formulation. HL-1 cardiomyocytes maintained greater than 70% viability at all tested concentrations of blank PLGA nanoparticles, and cellular uptake of nanoparticles increased in a concentration-dependent manner. COL-PLGA-DOX NPs had an IC50 of 331.8 μg/mL and killed approximately 80% of hypertrophic HL1 cardiomyocytes within 48 hours, with efficacy similar to free doxorubicin and significantly greater cell death than untreated controls. Lastly, an *ex vivo* porcine heart study suggested that the nanoparticles remained more localized near the injection site and exhibited less spatial dispersion than alcohol. In summary, this proof-of-concept study supports COL-PLGA-DOX nanoparticles as a promising alternative to conventional alcohol septal ablation, with the potential to reduce unintended damage to healthy cardiac tissue.

## 1. Introduction

Hypertrophic cardiomyopathy (HCM), a genetic disease affecting up to 1 in 200 people globally, is caused by mutations in contractile sarcomeric proteins that result in abnormal thickening of the ventricular heart muscle. This condition most commonly affects the cardiac septum that separates the left and right ventricles [1–5]. The most common mutations that disrupt sarcomeric protein synthesis were found in *MYBPC3* (myosin binding protein C3 gene) and *MYH7* (myosin heavy chain 7) genes [1, 6–8]. HCM patients often experience thickening of the left ventricular wall of more than 13 mm, left ventricular outflow tract obstruction (LVOTO, non-dilated left ventricle), normal or increased ejection fraction at early stage, atrial or ventricular arrhythmias, reduced ejection fraction at later stages and heart failure, and/or sudden cardiac death SCD [1, 3, 6, 9–11]. HCM symptoms include shortness of breath or labored breathing (dyspnea), chest pain (especially during exercise), exertional angina, fatigue, and impaired consciousness including light-headedness, near-syncope, and syncope [12–15].

Most HCM cases do not require heart transplants, and depending on the severity of the disease HCM may be treated with pharmaceutical drugs such as beta-blockers, calcium channel blockers, sodium channel blockers, and most recently myosin inhibitors such as mavacamten [16–21]. When medication alone is not sufficient to relieve symptoms, the current gold standard, septal myectomy, is performed through the aortic opening to remove extra muscle tissue via resection using a scalpel [22–24]. While this procedure has a high success rate with hopeful long-term results, many elderly patients are poor surgical candidates and require a less invasive treatment option [22–24]. In these cases, cardiologists use the alcohol septal ablation (ASA) technique. During the ASA procedure,1-4 mL of pure alcohol is released into a septal perforator (artery) into the septum to destroy part of the septal muscle via necrosis [24, 25]. The dead myocardium is removed from the body via phagocytosis, allowing the shrinkage of the overgrown septum and thus reducing the blockage of LVOTO [24, 25]. However, ASA has many inadequacies that cannot be overlooked.

Long-term complications are relatively common, including first and second-degree atrioventricular block, ventricular fibrillation/tachycardia, left bundle branch block, complete heart block, and occasionally ventricular septal defects [25–30]. The most common of these complications is atrioventricular block, which occurs in patients of all ages with HCM and requires implantation of a permanent pacemakers in 9-20% of cases [31–35]. Procedural risk of death is relatively high with a periprocedural mortality rate of ∼2%, and new intraventricular conduction defects (IVCDs) can be detected in 62% of patients following ASA [36–39]. These events are the consequence of considerable myocardial necrosis due to lack of control of alcohol localization and diffusive distribution following injection, even with the use of occlusion balloons during ASA procedure [40–46]. While radiopaque ethiodized oil-alcohol may improve targeting of ASA, it does not reduce the risk of excessive tissue destruction related to alcohol diffusion or unintended cardiac or systemic delivery via collaterals [47]. In short, the alcohol injected into the heart during the procedure is successful in killing the excess septal tissue, but in doing so damages an indiscriminate amount of functional cardiac tissue as well.

An alternative septal ablation approach, which provides a controllable delivery ensuring accurate local ablation, is thus needed to shrink the excess septal tissue in a more accurate manner. Recently, the cyanoacrylate (super glue) has been investigated as an alternative treatment option in human patients [48–50]. In cyanoacrylate septal ablation, the delivery of super glue to the hypertrophied region of the heart is similar to the ASA technique. Each patient that underwent super glue septal ablation had a reduction in left ventricular outflow gradient and in septal size [48–50]. No significant complications occurred during surgery and up to 6 months after surgery; however, this super glue approach still experienced challenges in efficacy and long-term safety [48–50].

To address this limitation, we designed a novel nanoparticle-based ablation system intended to enable more localized and controlled delivery of the therapeutic agent. By replacing pure alcohol with a nanoparticle-based ablation agent, the new system has the potential to reduce off-target ablation and improve the spatial precision of treatment. Based on this rationale, we developed the collagenase (COL)-coated, doxorubicin (DOX)-loaded, degradable poly lactide-co-glycolic acid (PLGA) nanoparticles (NPs), with the goal of facilitating local drug delivery, promoting the breakdown of the fibrotic network in HCM tissue, and inducing controlled, localized death of hypertrophic cardiomyocytes, ultimately reducing septal thickness. In this proof-of-concept study, we reported: (i) the development and characterization of COL-PLGA-DOX nanoparticles; (ii) the efficacy of COL-PLGA-DOX nanoparticles in inducing hypertrophic cell death using an *in vitro* cell culture model; and (iii) the localized spatial distribution of Cy5-labeled nanoparticles following delivery via a septal perforator in an *ex vivo* porcine heart study.

## 2. Materials and Methods

### 2.1 Materials

Dimethyl sulfoxide (DMSO), dichloromethane (DCM), polyvinyl alcohol (PVA), and collagen coating solution were purchased from Millipore Sigma. Doxorubicin HCl (DOX) was purchased from Cayman Chemicals. Poly(lactide-co-glycolide) (PLGA 50:50 Mw 25-35 kDa) and PLGA-NHS (20-40 kDa) were purchased from PolySciTech®. Collagenase (COL) was purchased from Fisher Scientific. Porcine hearts were obtained from a local abattoir (Fischer’s Meat Market, Muenster, TX) and were immediately transported to the University of Texas at Arlington in PBS and on ice for *ex vivo* experiments. Cy5 was purchased from Lumiprobe. HL1 cardiomyocytes were purchased from Millipore Sigma and maintained in Claycomb medium supplemented with 10% FBS, 100 U/mL penicillin, 100 ug/mL streptomycin, 0.1 mM norepinephrine, and 2 mM L-glutamine.

### 2.2 Fabrication of Nanoparticles

DOX-loaded PLGA NPs were prepared by a standard double emulsion process (**Figure 1**). Briefly, 100 mg of PLGA (90% PLGA 50:50, 10% PLGA-NHS) was dissolved in 3 mL DCM. PLGA-NHS was used to allow for the conjugation of COL to the surface of the NPs (described at a later step). DOX was dissolved in DMSO to obtain the drug solution. Once PLGA was completely dissolved, the drug solution was added dropwise on a stir plate at room temperature. The resulting oil emulsion was then sonicated on ice for 3 minutes at 30% power (Sonicator, Biologics Inc.) and was then added to 5% PVA on a stir plate at room temperature. This solution was then ultrasonicated at 25 amps (Branson ultrasonicator). After overnight stirring at room temperature, the NPs were washed with deionized water and were collected by ultracentrifugation followed by lyophilization. Blank PLGA NPs were also fabricated using the same process as above, without the addition of DOX. Similarly, dye-loaded NPs were fabricated, replacing the DOX step with FITC or Cy-5 for *in vitro* cell uptake studies and *ex vivo* studies, respectively.

**Figure 1.**
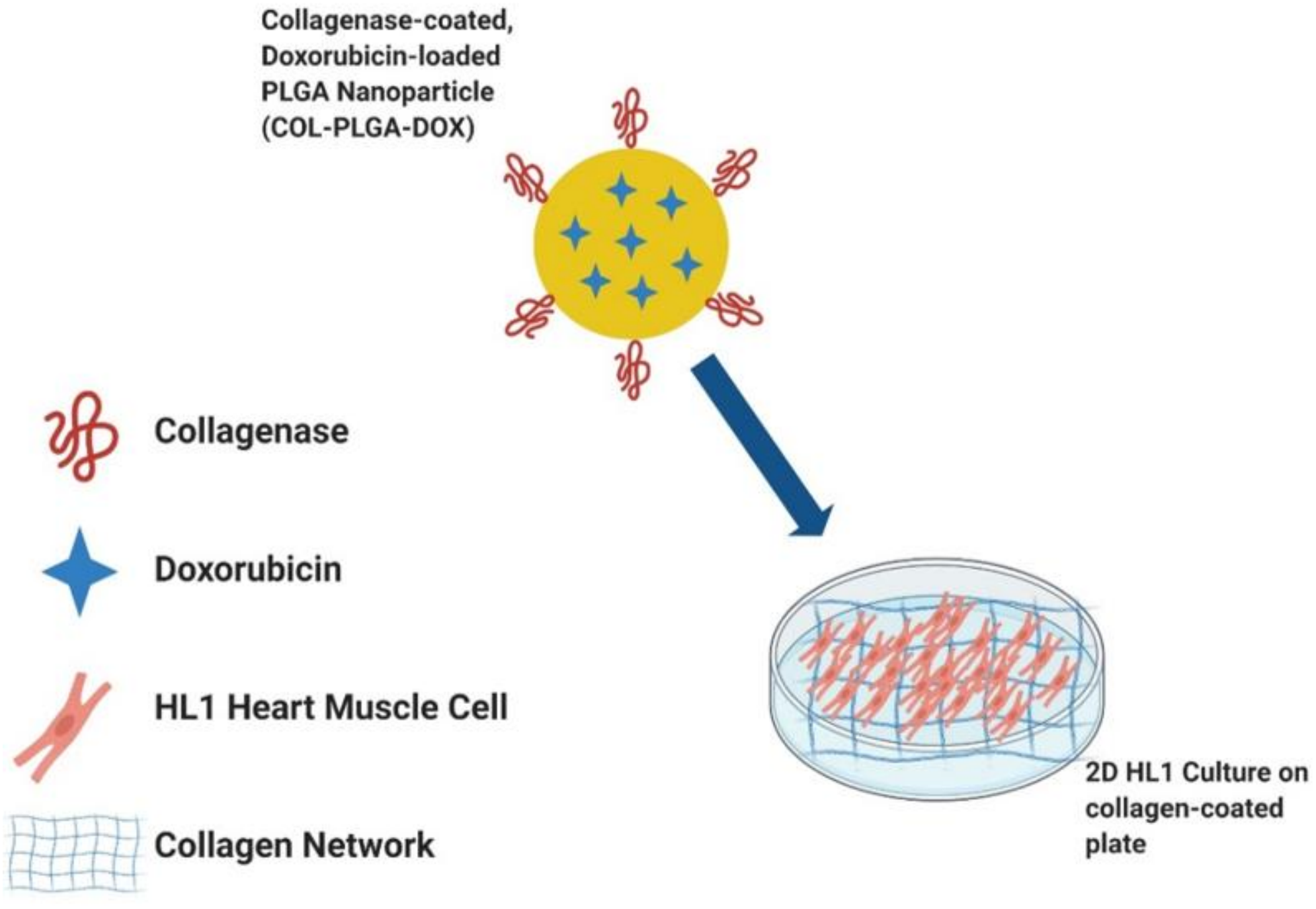
Schematic illustration of the design of collagenase-coated, Doxorubicin-loaded PLGA nanoparticle system and *in vitro* validation of cell killing efficiency using a hypertrophic HL1 cell culture.

To conjugate COL to the surface of the DOX/Cy5 loaded PLGA particles, 20 μg (per 10 mg of NPs) of COL were added to an NP solution in PBS (1 mg/mL). The solution was incubated overnight at 4°C. Following the incubation, the NPs were collected by washing the NPs by ultracentrifugation at 15,000 rpm for 30 minutes. The supernatant was used to determine peptide conjugation efficiency. Pellets were resuspended in DI water and were lyophilized for further studies.

### 2.3 Nanoparticle Characterizations: Surface charges, Size, and Morphology

Using a dynamic light scattering (DLS) technique, particle size and surface charges were measured using a ZetaPALS zeta potential analyzer (Brookhaven Instruments Inc.). The morphology of the particles was also analyzed using transmission electron microscopy (TEM, JOEL 1200EX). A drop of particle solution (2 mg/mL) was placed on a Formvar-coated 200-mesh copper grid (Electron Microscopy Sciences, Hartfield, PA) at room temperature and allowed to air-dry followed by treatment with 0.1% uranyl acetate solution. The sample was then inserted into the TEM instrument for observation.

### 2.4 FT-IR Analysis for Collagenase Conjugation

Collagenase conjugation was confirmed by Fourier-transform infrared spectroscopy (FT-IR). Briefly, collagenase-coated NPs loaded with DOX were freeze-dried overnight, and the freeze-dried material was used to determine FT-IR spectra from the surface of NPs and the spectra were analyzed by plotting in origin software.

### 2.5 Cytotoxicity Analysis of Nanoparticles

HL-1 Cardiomyocytes were seeded at a density of 20,000 cells/well in a 96-well plate coated with collagen to mimic the fibrotic environment of HCM. Cells were incubated overnight to facilitate cell attachment. The cells were then incubated with blank (non-drug loaded) PLGA NPs at a concentration of 1-1000µg/mL. After 24-hour incubation, cell viability was measured using MTS cell viability assays (CellTiter 96®Aqueous One Solution Cell Proliferation Assay, Promega).

### 2.6 Cellular Uptake of Nanoparticles

Cell uptake of the PLGA NPs was determined by measuring the FITC-labeled PLGA NPs that were internalized by the cells. HL1 cardiomyocytes were seeded at a seeding density of 20,000 cells/well in a collagen-coated 96-well plate. After overnight attachment, the cells were incubated with the FITC-PLGA particles at concentrations of 50, 100, and 250 µg/mL at 37°C for 2 hours. Afterward, cells were washed with sterile 1X PBS three times and were lysed using Triton X-100. To quantify the NPs internalized by the cells, the cell lysate fluorescence intensity of FITC at wavelengths of λ_ex_ 495 nm and λ_em_ 519 nm was measured using a plate reader. The fluorescence intensity was normalized against the amount of total protein from cells per well using bicinchoninic acid assay (BCA) as per the manufacturer’s protocol (PierceTM BCA Protein Assay Kit, Thermo Scientific).

HL1 cell uptake of FITC-PLGA was also visualized by fluorescent imaging. HL1 cardiomyocytes were seeded at 30,000 cells/chamber on an 8-chamber microscope slide coated with collagen. After overnight attachment, HL1 cells were subjected to 50 µg/mL, 100 μg/mL, and 250 μg/mL of FITC-PLGA NPs for 2 hours. Then, cells were washed three times with 1X PBS followed by fixation for 30 minutes in 4% paraformaldehyde and later stained with NucBlue (ThermoScientific). The cells were then observed under a fluorescent microscope (Cytoviva, Inc).

### 2.7 *In vitro* Hypertrophic Cell Killing Studies

The *in vitro* killing efficiency of COL-PLGA-DOX NPs was determined by cytotoxicity assays. Briefly, HL1 cardiomyocytes were seeded at a seeding density of 20,000 cells per well on a collagen-coated 96-well plate and cultured overnight. A relatively high seeding density was used to improve the adherence stability of HL-1 cells on collagen-coated substrates and to compensate for a relatively slower proliferation rate. The cells were treated with 1 µM of endothelin-1 (ET-1, FisherScientific) to induce hypertrophy of the cells and were cultured for 48 hours. Cells were then treated with 2.6 µg/mL (IC50) and 4.16 µg/mL (IC75) of free doxorubicin and the IC50 and IC75 NP equivalents based on the drug loading results. Untreated cells and cells treated with Triton-X served as the positive and negative controls, respectively. After 48 hours, cell death was determined by MTS assays (CellTiter 96®Aqueous One Solution Cell Proliferation Assay, Promega).

### 2.8 *Ex vivo* Delivery of Nanoparticles

1 mL (1mg/mL) of each COL-PLGA-Cy5 NP and PLGA-Cy5 NP solution was injected into the septum via the uppermost septal perforator of the left anterior descending coronary artery of the fresh native porcine hearts using a 21-gauge needle. After delivery, images of the hearts were taken using a custom-built fluorescent microscope [51]. 1 mL of Cy5-Ethanol injected into the hearts was used as a control. After the initial image, each heart was washed with PBS and reimaged to capture NP distribution under flow conditions. The resulting Cy5 fluorescence patterns allowed for a qualitative assessment of the extent of diffusion of each formulation within the septal region.

### 2.9 Statistical Analyses

All values are reported as the mean ± standard deviation (SD), where a *p*-value less than 0.05 was considered statistically significant. Two-way analysis of variances (ANOVA) was performed to quantify the statistical significance of the cytocompatibility, cell uptake, and *in vitro* killing assays. All statistical analyses were conducted in RStudio (R Foundation for Statistical Computing, Vienna, Austria).

## 3. Results

### 3.1 Nanoparticle characterizations

The biodegradable PLGA nanoparticles were successfully fabricated using the double emulsion technique. The PLGA-DOX and COL-PLGA-DOX NPs had a mean diameter of 203 ± 37.4 nm and 181 ± 40.0 nm, respectively (**Figure 2A**). The zeta potentials of PLGA-DOX and COL-PLGA-DOX were −8.6 ± 1.6 mV and −8.5 ± 0.6 mV, respectively. TEM images revealed a spherical, smooth morphology for both NP groups (**Figure 2B**). The drug (DOX) loading efficiency was determined to be ∼70%. DOX release kinetics revealed that, over a period of 14 days, >50% of the drug was released, with a sharp increase in drug release within 2 days (**Figure 2C**).

**Figure 2:**
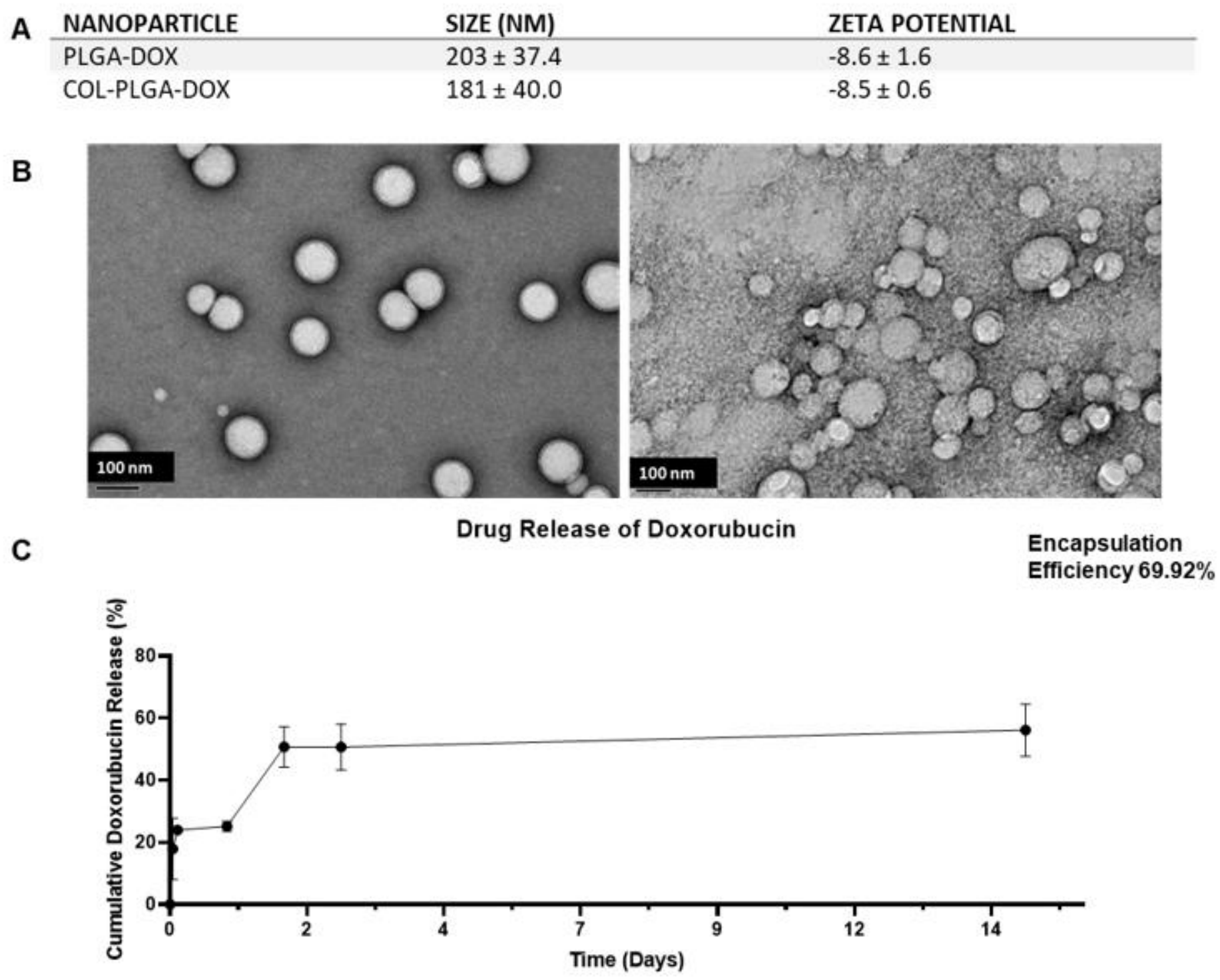
(A) Average NP size and zeta potential. (B) Representative TEM images of PLGA-DOX NPs (left) and COL-PLGA-DOX NPs (right). (C) Drug release kinetics of Doxorubicin.

### 3.2 Collagenase Conjugation Analysis

The incorporation of the components of the nanoparticles was analyzed using FT-IR spectra analysis. The C=O stretch can be seen due to carbonyl vibration in the ester linkage in plain PLGA NPs, PLGA-DOX, and COL-PLGA-DOX at 1750, 1750 & 1751 cm^-1^, respectively, indicating the presence of the polymer nanostructure (**Figure 3A**). The spectrum of DOX shows peaks at 2927 cm^-1^ (C-H bond) and 1076 cm^-1^ (C-O bond). The peaks of DOX are slightly shifted (2965 cm^-1^ and 1083 cm^-1^) in the PLGA-DOX NPs spectrum and (2960 cm^-1^ and 1083 cm^-1^) in the COL-PLGA-DOX NP spectrum, respectively, representing the presence of DOX in the PLGA NPs. The characteristic peak for collagenase is seen at 1635 cm^-1^ (Amide I) and the peak is also seen at 1640 cm^-1^ on the COL-PLGA-DOX NP spectrum showing collagen conjugation. There is also the presence of Amide-III (C-N stretching) in collagenase at 1235 cm^-1^ and 1265 cm^-1^ in COL-PLGA-DOX NPs. Free collagenase shows an average C-H stretching at 2935 cm^-1^ which is shifted at 2960 cm^-1^ overlapping the C-H stretch due to DOX in COL-PLGA-DOX NPs (**Figure 3B**).

**Figure 3.**
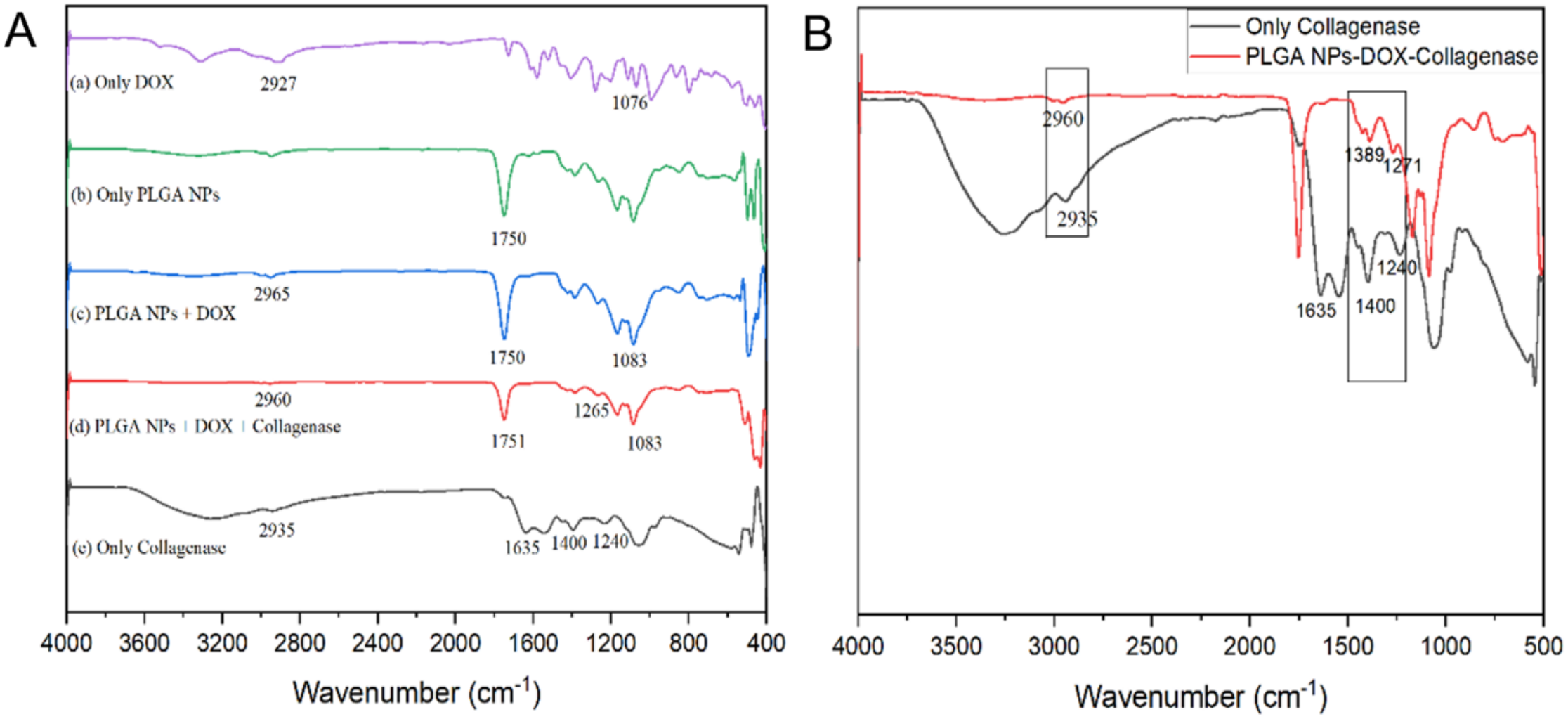
FTIR spectra analysis. (A) FT-IR of free Doxorubicin, plain PLGA NPs, PLGA-DOX NPs, COL-PLGA-DOX NPs, and free collagenase. (B) FT-IR of free collagenase and COL-PLGA-DOX NPs.

### 3.3 Cytocompatibility of PLGA Nanoparticles and Cell Uptake of COL-PLGA-DOX Nanoparticles

The PLGA NPs exhibited greater than 70% cytocompatibility at all concentrations with HL1 cardiomyocytes by MTS assays (**Figure 4A**). HL1 cell uptake of COL-PLGA-DOX NPs was determined by measuring fluorescence (NPs internalized by cells) normalized to the amount of protein using a spectrophotometer (**Figure 4B**). NPs were taken up by the cell in a dose-dependent manner, with a significantly larger number of NPs taken up at 100 and 250 μg/mL compared to the lower dose of 50 μg/mL. Fluorescence microscopy confirmed the dose-dependent response with a much larger accumulation of NPs (green) in HL1 cells with the higher NP doses.

**Figure 4:**
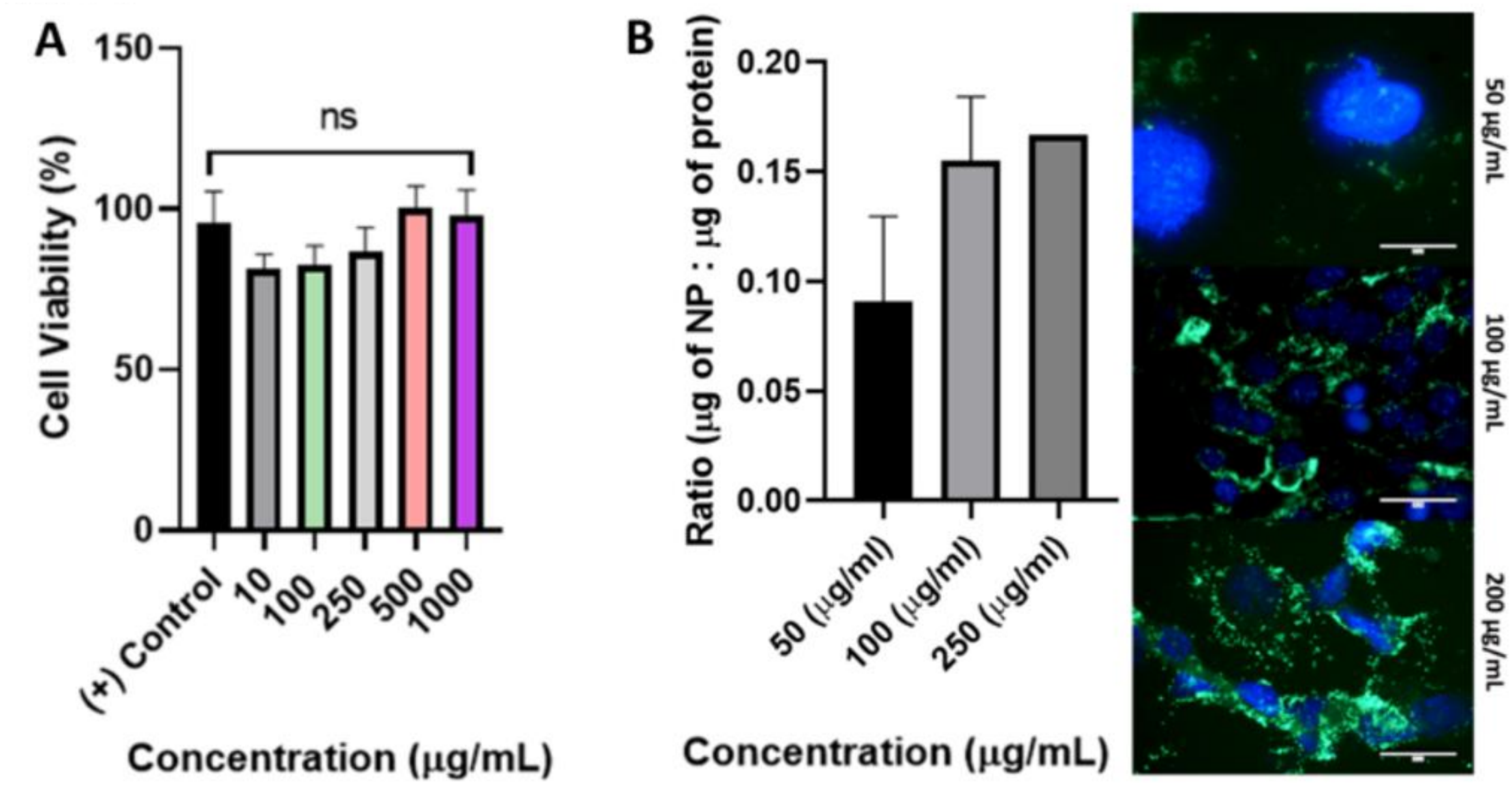
(A) Cell viability of PLGA NPs with HL1 cells. Viability increases as NP concentration increases. (B) Cell uptake study of Cy5-labeled NPs. Cell uptake increases as the concentrations of NPs increases.

### 3.4 Efficiency of COL-PLGA-DOX Nanoparticles in Inducing Hypertrophic Cell Death

To better determine the therapeutic dose of COL-PLGA-DOX NPs, we performed a Picogreen assay to ascertain the IC50 (half maximal inhibitory concentration) of DOX with HL1 cells (**Figure 5A**). Additionally, we determined the IC50 of COL-PLGA-DOX which is used to inhibit exposed heart cells to half their original number (**Figure 5B**). The IC50 of COL-PLGA-DOX was determined to be 331.8 μg/mL. The therapeutic efficacy of COL-PLGA-DOX was determined by adding the NPs to the ET-1-stimulated (hypertrophic) HL1 cardiomyocytes and measuring cell death via cytotoxicity assays. Untreated and Triton-X treated cells were used as positive and negative controls, respectively. Cells were treated with free DOX IC50 (2.6 µg/mL DOX) and IC75 (4.16 µg/mL DOX), and IC50 & IC75 equivalent COL-PLGA-DOX NPs (**Figure 5C**) for 48 hours. Within 48 hours, COL-PLGA-DOX treatments killed ∼80% of cells, similar to free DOX. These results show that our NPs are as effective as free DOX when added to hypertrophic HL1 cells, and cell death of all treatment groups were statistically significantly different when compared to the untreated group (*p* < 0.001).

**Figure 5:**
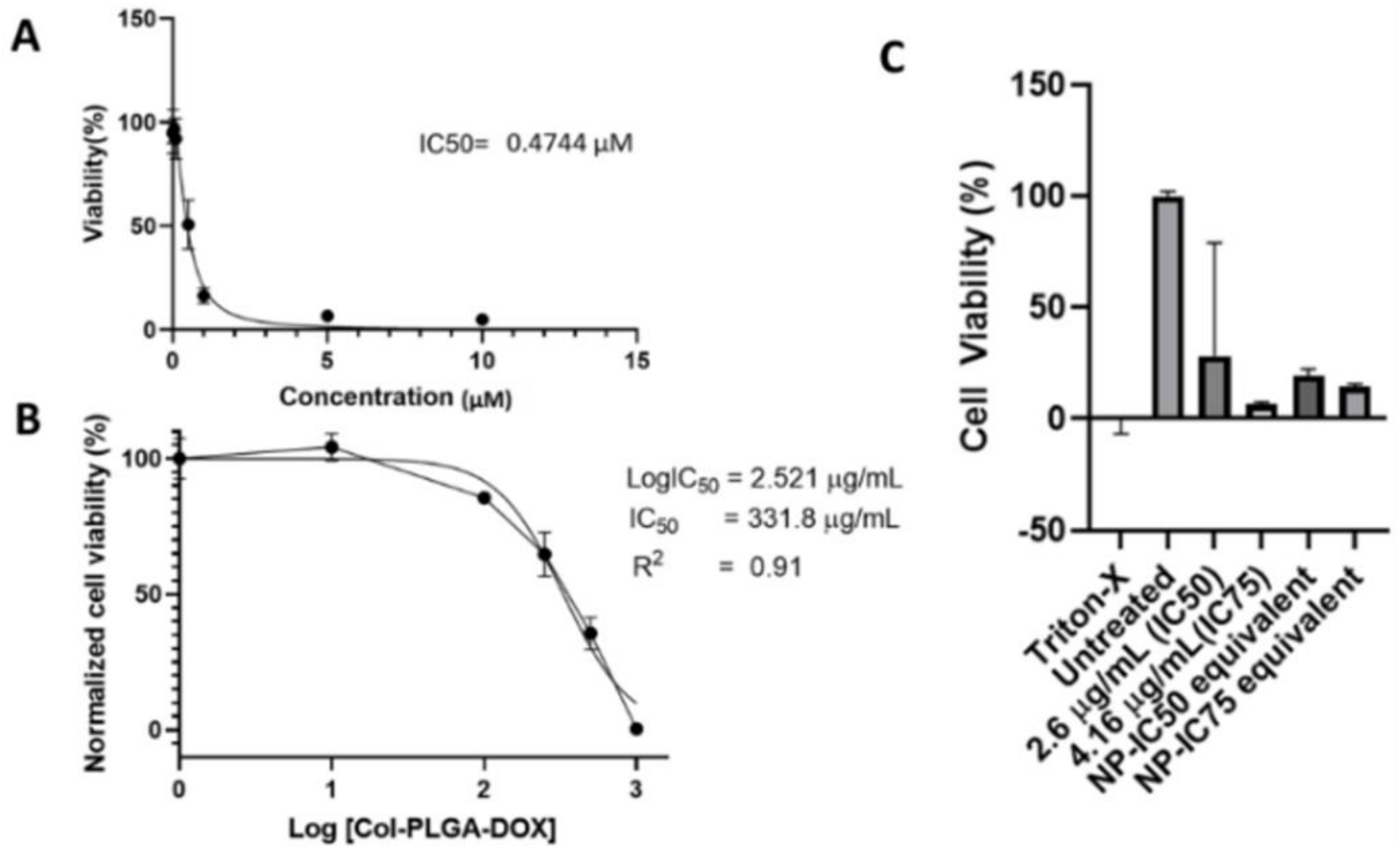
(A) IC50 of doxorubicin on HL-1 cardiomyocytes. (B) IC50 of COL-PLGA-DOX on HL-1 cardiomyocytes. (C) Cell viability after treatment with IC50 and IC75 of free doxorubicin and IC50 and IC75 of COL-PLGA-DOX.

### 3.5 Localized Spatial Distribution Demonstrated by the *ex vivo* Study

1 mL of Cy5-Alcohol, PLGA-Cy5, or COL-PLGA-Cy5 was delivered to fresh porcine hearts via the uppermost septal perforator with a 21-gauge needle (**Fig. 6A**). We found that Cy5-alcohol exhibited a relatively widespread distribution across the anterior septal surface, whereas PLGA-Cy5 displayed a more restricted distribution. Among the three formulations, COL-PLGA-Cy5 exhibited the most localized fluorescence pattern, both before and after washing (**Fig. 6B**). These observations suggest that the nanoparticle formulations remained more localized near the injection site, whereas alcohol dispersed more extensively toward the myocardial surface.

**Figure 6:**
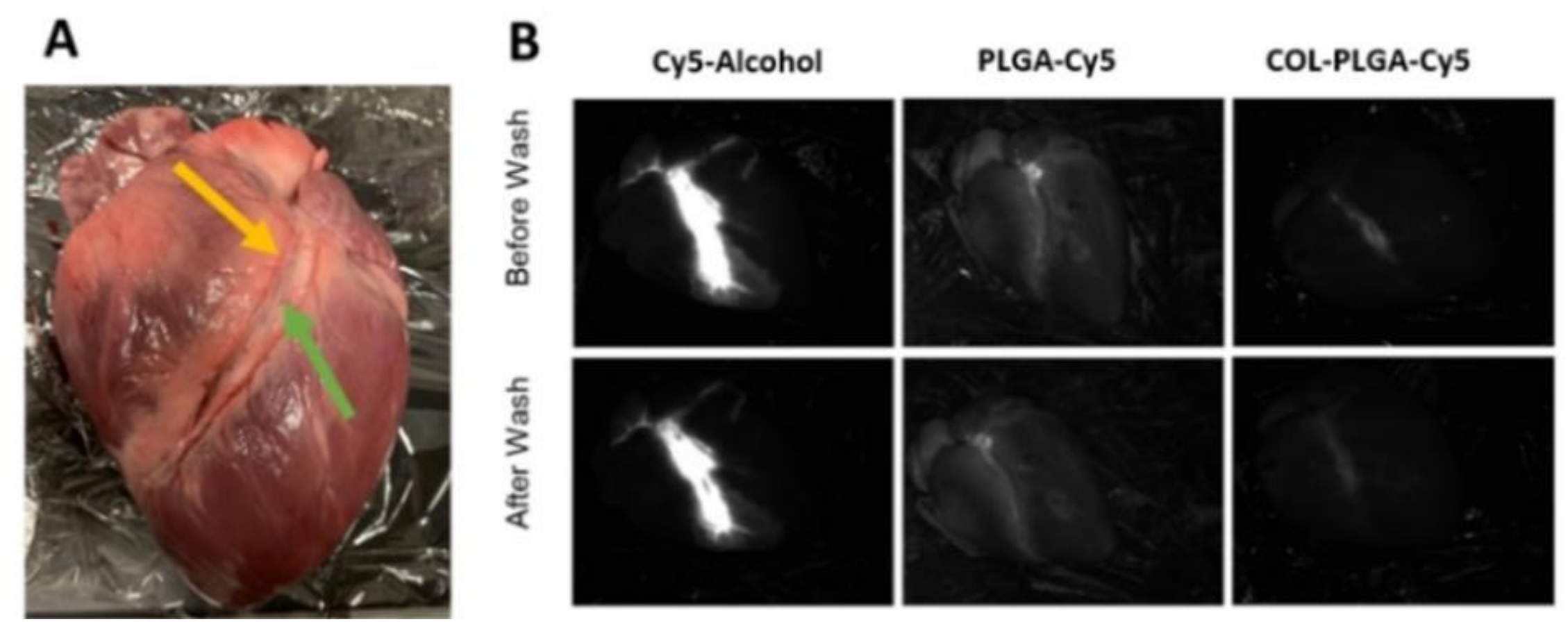
(A) Injection site on a fresh porcine heart (orange arrow) and visible septal perforator (green arrow). (B) Anterior view following treatments with Cy5-Alcohol, PLGA-Cy5, and COL-PLGA-Cy5.

## 4. Discussion

We designed a novel ablation system to replace pure alcohol in ASA, with the ultimate goal to achieve a controllable, localized septal tissue shrinkage and safer ablation. Due to its diffusive physicochemical properties, encapsulation of pure alcohol is extremely challenging. We hence proposed Doxorubicin as a new ablation agent. Doxorubicin loaded via PEGylated nano-liposomes (Doxil) is the first FDA-approved nano-drug for cancer treatments (e.g., lung cancer, breast cancer, and soft tissue sarcomas) with prolonged drug circulation time [52–54]. Doxorubicin was reported to induce cardiomyopathy in some cancer patients, and it was also noticed that the global cardiotoxicity of doxorubicin seemed to occur only after repeated exposure from multiple dosages, not from a single dosage [55]. More recently, Doxorubicin has been shown to reduce the size of the septal tissue in pigs with HCM [55, 56]. Christiansen *et al* demonstrated that, after doxorubicin injection, there was macroscopic dilatation, tissue reorganization, and tissue clearance, showing that doxorubicin was responsible for the clearance of unwanted hypertrophic cardiac tissue [55, 56]. Mechanistic study showed that doxorubicin-induced myocardial death occurred predominantly through apoptosis, followed by necrosis [57]. The capacity of doxorubicin to trigger necrosis is thus desirable as to mimic the effect of pure alcohol in diminishing overgrown septal tissue via a necrotic response. In addition, induction of apoptosis avoids the indiscriminate, transmural myocardium destruction that is responsible for many of the complications of ASA. We thus selected doxorubicin as a single dosage agent to achieve septal ablation and relieve the LVOTO associated with HCM [55, 56].

To achieve localized delivery of Doxorubicin, Poly Lactide-co-Glycolic Acid (PLGA) nanoparticles and collagenase-coating were chosen as the delivery means. Nanoparticles and microparticles have been used to achieve localized drug delivery in cardiovascular disease treatments, such as atherosclerosis and ischemic heart failure for many years, particularly PLGA copolymer particles [52, 53, 58–65]. As an FDA-approved biodegradable polymer, the PLGA nanoparticles are safe and effective for drug-loading and delivery, and we chose them as a reliable delivery means for septal ablation. The collagenase-coating of the doxorubicin-loaded PLGA particles also has the potential to target and lyse the overexpressed fibrotic ECM that is connected to the basement membrane of hypertrophic cells [66, 67]. By encapsulating Doxorubicin in collagenase-coated, degradable nanoparticles, this novel design enables a breakdown of the fibrotic network in HCM tissue, facilitating efficient localized doxorubicin-induced destruction of hypertrophic cardiomyocytes, and reducing overgrown HCM septal tissue.

In this study, we have successfully fabricated and characterized COL-PLGA-DOX NPs using a double emulsion technique. The drug release profile showed that within 48 hours, ∼50% of the drug was released. The polymer complex, presence of Doxorubicin, and collagenase conjugation were confirmed by FT-IR. The relatively rapid drug release from NPs during the first two days may be attributed, in part, to the relatively low molecular weight of PLGA, which may contribute to the initial burst release. This property of the NP material adds a new dimension to tailor the amount of drug release needed based on the extent of effected hypertrophic tissue. Overall, our COL-PLGA-DOX NP system offers the potential to control drug release, enhance drug bioavailability in situ, and facilitate targeted delivery through surface modification.

Cytocompatibility studies were performed to show that PLGA NPs had no negative effects on the viability of the cells. PLGA NPs had excellent cytocompatibility with HL1 cardiomyocytes. Cell uptake of COL-PLGA-DOX NPs showed a dose-dependent response, with more NPs taken up by the cell at higher NP concentrations. COL-PLGA-DOX NPs were tested in cell culture on collagen-coated plates to determine the effectiveness of the NPs to kill hypertrophied cardiomyocytes in a mimicked collagenous (fibrotic) environment. Within 48 hours of treatment with the IC50 and IC75 of COL-PLGA-DOX) ∼80-85% of cells were killed, similar to the rate of death caused by free, untargeted Doxorubicin, showing the success of these NPs in killing hypertrophied cells in a collagenous environment.

To further assess the localization of our drug delivery system, we performed *ex vivo* studies in freshly excised porcine hearts. An alcohol-Cy5 mixture was used as a control and the PLGA-Cy5 and collagenase-coated PLGA-Cy5 (COL-PLGA-Cy5) NPs served as our treatment groups. We found that Cy5-alcohol exhibited a more extensive fluorescence distribution across the anterior septal surface than either nanoparticle formulation. COL-PLGA-Cy5 NPs exhibited the most spatially restricted fluorescence pattern, suggesting greater localization near the injection site (**Fig. 6B**). Another factor to consider is the size of the NPs. COL-PLGA-Cy5 NPs were slightly larger than PLGA-Cy5 particles, which may have limited their diffusion and resulted in a smaller area of surface fluorescence. For localized treatment of HCM, larger NPs may be preferable to smaller NPs, and future studies investigating size-dependent diffusion may help elucidate this relationship. Overall, the *ex vivo* study suggests that collagenase-coated PLGA NPs have the potential to facilitate localized drug delivery to myocardial tissue and reduce the risk of unintended myocardial injury associated with conventional alcohol septal ablation.

Although our proof-of-concept results are encouraging, animal studies are necessary to confirm therapeutic HCM tissue reduction, conduction-system safety, and functional improvement. As a next step, we are currently conducting a small-animal study using an HCM mouse model to evaluate the preclinical safety and efficacy of the newly developed ablation system. Following a thoracotomy, the ablation solution is injected directly into the ventricular wall adjacent to the interventricular septum near the apex of the HCM mouse heart using a syringe and needle (intramyocardial injection). After successful validation in the small-animal model, studies using a porcine HCM model with clinically relevant delivery via a septal perforator will be needed to further evaluate the preclinical safety and efficacy of the system.

## 5. Conclusion

This proof-of-concept study demonstrates that collagenase-coated, doxorubicin-loaded PLGA nanoparticles have the potential to achieve effective ablation of hypertrophied cardiomyocytes and localized drug delivery. The nanoparticles showed suitable physicochemical properties, controlled doxorubicin release, good cytocompatibility in their unloaded form, dose-dependent cellular uptake, and cell-killing efficacy comparable to free doxorubicin. Most importantly, the *ex vivo* porcine heart study suggested that the nanoparticles remained more localized near the injection site and exhibited less spatial dispersion than alcohol. These findings support COL-PLGA-DOX nanoparticles as a promising alternative to conventional alcohol septal ablation, with the potential to reduce unintended damage to healthy cardiac tissue. The therapeutic efficacy, cardiac conduction system safety, and functional benefits of the nanoparticle-based ablation system will be assessed in an ongoing HCM mouse study using direct intramyocardial injection and a future porcine HCM study using septal perforator delivery.

## Acknowledgments

This work was supported by NIH grant HL159599 (J.L.) and, in part, by NIH grants HL158204 (K.N.), HL175960 (Y.H.), and HL157050 (Z.L.).

## Notes

### Competing Interest Statement

The authors have declared no competing interest.

